# Dispersal bottlenecks preserve reactivity in spatial foodwebs

**DOI:** 10.64898/2026.12.12.773389

**Authors:** Edita Folfas, Ana Arevalo Cardona, Ashkaan K. Fahimipour

**Affiliations:** Department of Biological Sciences, Florida Atlantic University, Boca Raton, FL, USA; Center for Complex Systems, Florida Atlantic University, Boca Raton, FL, USA

**Keywords:** Dispersal, Metacommunity, Transient dynamics, Network

## Abstract

Dispersal connects ecological communities across landscapes, but it also provides a route for local disturbances to spread. We can then ask whether a community’s localized response to disturbance predicts its dynamics at this larger scale. Reactivity, the tendency of a community to amplify a perturbation before eventually returning to equilibrium, is one such response. Here we show that the persistence of reactivity across spatial systems is governed by the topology of the dispersal network, namely the arrangement of dispersal corridors and not simply their numbers. By deriving a master reactivity function for ecological networks on all dispersal networks, we show that even a single sufficiently severe spatial bottleneck can preserve disturbance amplification, regardless of how well connected the rest of the landscape is. Losing only a few strategically located corridors can therefore restore amplification that an intact landscape had suppressed, even when no habitat patches are lost. More generally, our results show that a small number of key corridors govern the transient dynamics of an entire landscape, and predict that a search for severe dispersal bottlenecks can reveal which metacommunities are prone to respond violently to disturbance, and which movement pathways are most worth restoring.

## Introduction

Ecological networks such as foodwebs frequently undergo disturbances, either from natural or anthropogenic sources. When disturbed, these systems do not always return directly to their pre-perturbed state. Instead, species interactions can cause an initial disturbance to grow, producing amplified changes in population abundances before recovery eventually occurs [1–4]. These *reactive* transient responses have received increasing theoretical and empirical attention [5–7] because short-term amplification of disturbance is now known to have lasting consequences for communities [3]. When amplified, regular disturbances can push systems of interacting species across critical thresholds, leading to local extinctions, changes in community composition, or shifts toward alternative states [3, 4, 6, 8, 9]. Thus, how a foodweb responds immediately after a disturbance is often as important as whether it can *eventually* return to equilibrium [3, 9].

The reactivity of a foodweb depends on the interactions among its constituent species [10]. In large foodwebs, transient amplification can usually be traced to small subsets of interactions, or network motifs [6], while theory predicts that larger foodwebs with stronger interactions will exhibit higher reactivity [4] and extinction rates [9] overall. In natural ecosystems however, foodwebs are not isolated. Communities are connected by dispersal across landscapes, and the resulting metacommunity’s [11, 12] spatial structure is known to influence long-term dynamics, including stability properties and the formation of self-organized spatial patterns [13–16]. Studies of reactivity in spatial systems have shown that it depends on the scale of disturbance and is similarly linked to both species extinctions and pattern formation [17–23]. Yet how the particular arrangement of dispersal links in space, or the spatial network’s *topology*, influences foodweb reactivity at these scales remains unclear. Here, we show that habitat network topology determines whether a locally reactive foodweb actually exhibits reactive dynamics at the scale of the metacommunity. We first demonstrate this phenomenon using simulations of a simple consumer-resource system on a fully connected three-patch network from which a single dispersal corridor is removed. We then develop a general analytical theory showing that the suppression of reactivity occurs when the Fiedler value [24, 25] of the dispersal network, which relates to the rate of diffusive mixing across structural bottlenecks, exceeds a sharp threshold. We further show how the Fiedler value relates to the network’s *maximum degree* and *Cheeger constant* [25–28], allowing us to identify classes of networks in which reactivity is guaranteed to be suppressed or retained. Together, these results demonstrate how the particular arrangement of dispersal connections in space determines the transient response of metacommunities to disturbance.

### An illustrative example

We first illustrate the effect of spatial topology on reactivity using a consumer–resource model on a fully-connected three-patch network that experiences a dispersal link loss (Fig. 1, insets). Within each patch, resources grow logistically and are consumed according to a mass-action functional response, and we assume both species depart patches at a common rate *δ*. Most of these assumptions will be relaxed in the next section where we develop the theory for arbitrary interaction and patch networks. The dynamics are

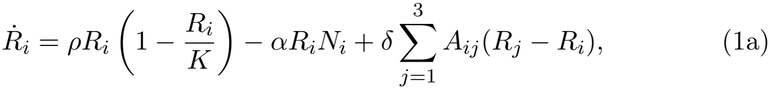

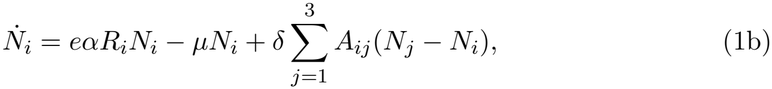

where *R*_*i*_ and *N*_*i*_ denote resource and consumer densities in patch *i* ∈ {1, 2, 3}, *ρ* is the intrinsic resource growth rate, *K* is the resource carrying capacity, *α* is the consumer attack rate, *e* is the conversion efficiency, *µ* is the consumer mortality rate, and *δ* is a common dispersal rate. The adjacency matrix **A** specifies the spatial network, with *A*_*ij*_ = 1 if patches *i* and *j* are connected and *A*_*ij*_ = 0 otherwise. This class of systems has a spatially homogeneous equilibrium at which the abundance of each species is identical across patches [13]. The corresponding local (*i*.*e*., nonspatial) equilibrium is obtained by setting the local population growth rates to zero, 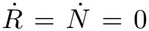, without the dispersal terms. This gives **x**^*⋆*^ = (*R*^*⋆*^, *N*^*⋆*^), where

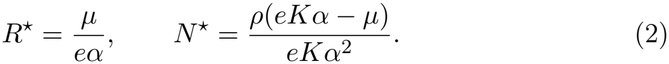

**Figure 1:**
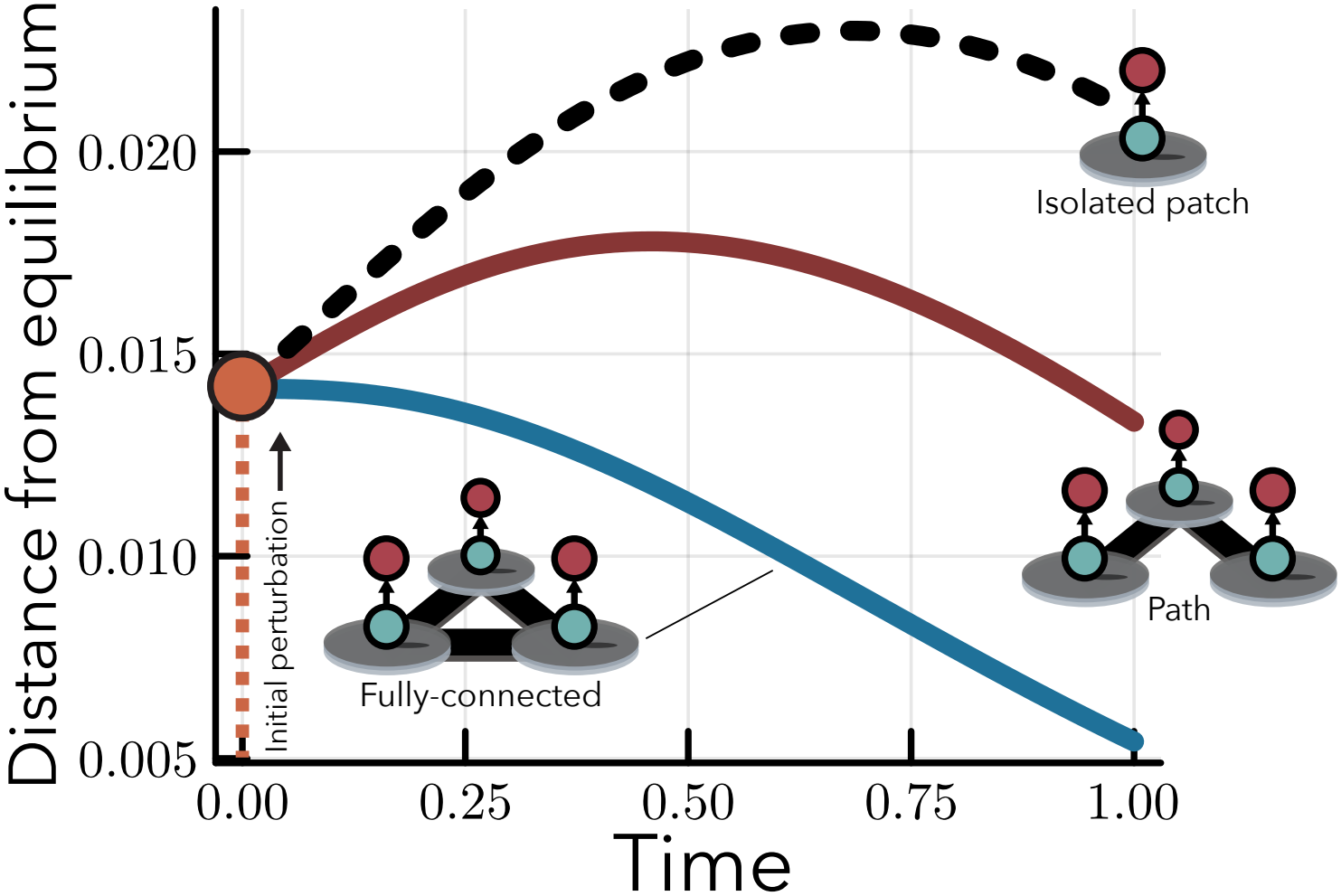
Suppression of reactivity in space. Amplification of disturbance in an isolated patch (**black** dashed), a path network with *M* = 3 patches (**red**), and a fully-connected network with *M* = 3 patches (**blue**). Dynamics are given by the consumer–resource model in eq. 1. Parameters are *ρ* = 5, *K* = 8, *α* = 1, *e* = 0.8, *µ* = 0.5, and *δ* = 0.45.

The corresponding metacommunity equilibrium is 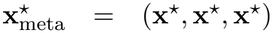. Depending on the parameters and spatial network structure, this equilibrium can be reactive or nonreactive. When reactive, sufficiently small perturbations initially increase the distance from equilibrium before eventually decaying.

To examine this transient response, we first apply a spatially heterogeneous perturbation to the fully-connected three-patch metacommunity (Fig. 1, leftmost network inset). The distinction between homogeneous and heterogeneous perturbations, and its implications for reactivity, is discussed below where we develop the general theory. Patch-level states are initialized as **x**_1_(0) = **x**^*⋆*^ +*ϵ***v, x**_2_(0) = **x**^*⋆*^, and **x**_3_(0) = **x**^*⋆*^ − *ϵ***v**, where *ϵ* = 0.01 and **v** is a fixed perturbation vector. We then numerically integrate the full metacommunity system, denoting its state by **x**(*t*), and measure its distance from the homogeneous equilibrium, 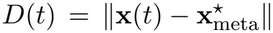. Numerical integration was performed using the CVODE solver with the backward differentiation formula method, implemented in `Sundials.jl` [29–31] for `Julia` v1.13 [32].

In the absence of diffusion, the metacommunity’s reactivity is equivalent to that of the isolated local foodweb, which also provides an upper bound on metacommunity reactivity (Fig. 1, **black** curve), consistent with results for continuous-space systems [22] (*also see* **General theory**). We therefore chose parameters that make the local foodweb reactive, allowing us to then isolate the effects of metacommunity structure on transient amplification. At a moderate diffusion rate of *δ* = 0.45, the spatially heterogeneous perturbation no longer grows initially. Instead, *D*(*t*) returns monotonically toward equilibrium, without a transient increase (Fig. 1, **blue** curve). We refer to such suppression of transient amplification by dispersal on a patch network as *reactive damping*. We next examine how the loss of a dispersal link in the three–patch network affects the observed reactive damping. Keeping all parameters including the diffusion rate *δ* unchanged, we remove edge (1, 3) from the spatial network (Fig. 1, network insets) and apply the same disturbance as before. Removing this single dispersal link restores reactive dynamics. Now, the disturbance initially amplifies and spreads to the unaffected patch before the system eventually returns to its pre-perturbed state (Fig. 1, **red** curve). Note that the maximum amplification remains weaker than in the isolated foodweb.

This straightforward example shows how dispersal can damp transient amplification in a metacommunity, and how losing a single link can restore reactivity by weakening that damping. In the next section, we develop a general theory to establish how damping depends on spatial network structure, without relying on a limited set of example networks or parameter values.

### General theory and master reactivity functions

To understand how spatial network structure modifies transient growth, consider a metacommunity of *S* interacting species distributed across *M* patches. Dispersal across the spatial patch network is governed by an unweighted graph Laplacian **L** = **D** − **A** ∈ ℝ^*M*×*M*^, where **A** is the adjacency matrix and **D** is the diagonal matrix of node degrees. Let **x**_*i*_ ∈ ℝ^*S*^ denote the vector of species densities in patch *i*. The local population dynamics in each patch are described by a nonlinear vector field **f** : ℝ^*S*^ *→* ℝ^*S*^, which governs changes in species densities according to 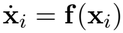.

Let **x**^*\**^ denote a steady-state equilibrium of the local community dynamics, satisfying **f** (**x**^*\**^) = **0**. Linearizing the local dynamics around this equilibrium yields the local patch Jacobian **P**, with entries *P*_*ab*_ = *∂f*_*a*_*/∂x*_*b*_|_*\**_.

Interpatch dispersal is governed by a Jacobian-like coupling matrix **C** ∈ ℝ^*S*×*S*^, whose elements describe how the emigration rate of each species depends on the species densities in the source patch [13, 33]. Specifically, *C*_*ab*_ = *∂E*_*a*_*/∂x*_*b*_|_*⋆*_, where *E*_*a*_ is the emigration rate of species *a* and *x*_*b*_ is the density of species *b* in the source. For example, in eq. 1a, resource emigration is given by *E*_1_ = *δR*_*i*_, so that *C*_11_ = *δ* at equilibrium. Dynamics are then goverened by

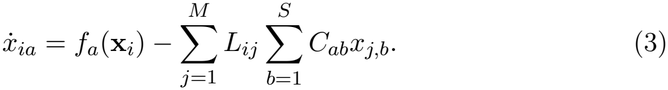

Expressed across all patches and species, the metacommunity Jacobian evaluated at the spatially homogeneous equilibrium is therefore [13, 14, 33]

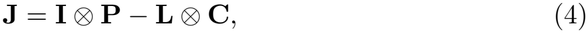

where ⊗ denotes the Kronecker product and **I** is the *M* × *M* identity matrix.

Reactivity is determined by the eigenvalues of the Hermitian part of the Jacobian matrix [1, 2]. Defining the symmetric Hermitian parts of the local and coupling matrices as 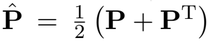 and 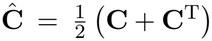, the metacommunity Hermitian becomes

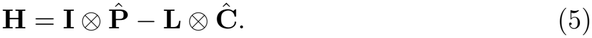

Because **L** is real and symmetric, its eigenvalues are real and nonnegative, with 0 = *κ*_1_ *< κ*_2_ ≤ *· · ·* ≤ *κ*_*M*_ for a connected network. The zero eigenvalue corresponds to the homogeneous spatial mode, while *κ*_2_ characterizes the network’s weakest-connected heterogeneous mode [25].

To separate spatial structure from local species dynamics, consider a perturbation of the form **r** ⊗ **s**, where **r** is an eigenvector of **L** with eigenvalue *κ*. The dynamics then satisfy

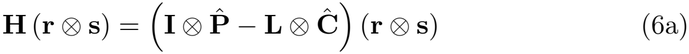

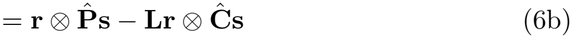

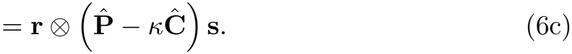

Thus, each spatial eigenmode evolves independently according to an *S* × *S* matrix 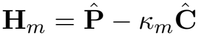, for *m* = 1, …, *M*. The full metacommunity dynamics can therefore be decomposed into *M* spatial modes, each with the same local species interactions but a different strength of diffusive coupling determined by the *m*th Laplacian eigenvalue, *κ*_*m*_. Because all Hermitian eigenvalues can be constructed in this way, its full spectrum is

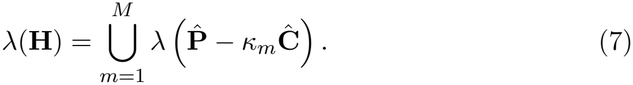

At this point, one could specify a spatial network, compute the eigenvalues of its Laplacian, and use eq. 7 to analyze a given ecological scenario. This works one network at a time. A more general view treats *κ* as an unknown, real-valued parameter. The relationship between spatial structure and reactive damping can then be captured for all patch networks at once [13, 14]. With this interpretation of *κ*, we define the *master reactivity function* as

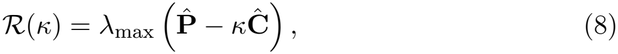

where *λ*_max_ denotes the leading eigenvalue, which is the eigenvalue with the largest real part. The function gives the maximum initial amplification rate available to a perturbation in a spatial mode. We can now see that the effects of spatial network topology on metacommunity transient dynamics enter solely via the spectral properties of the spatial network represented by *κ* [13].

Assuming the local foodweb in isolation is already reactive, 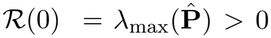, and that species do not engage in cross-diffusion such that the dispersal coupling matrix is positive definite, **Ĉ** *≻* 0, the master reactivity function is continuous and strictly decreasing with *κ*. This occurs since, for real symmetric matrices, adding a negative definite matrix shifts the entire spectrum downward, guaranteeing that the maximum eigenvalue *λ*_max_ decreases monotonically with *κ*. This means that *ℛ*(*κ*) eventually becomes negative as *κ* increases. Thus, there exists a unique effective coupling, *κ*_crit_, satisfying *ℛ*(*κ*_crit_) = 0. Modes with *κ < κ*_crit_ are reactive, whereas modes with *κ > κ*_crit_ do not exhibit amplification. This also proves that diffusion on a spatial network cannot increase the maximum possible initial amplification of a nonreactive local community. Because *ℛ*(*κ*) ≤ *ℛ*(0) for all *κ* ≥ 0, adding dispersal in space cannot make a locally nonreactive system reactive.

The modal structure also reveals a spatial filtering effect. The homogeneous mode corresponds to the smallest Laplacian eigenvalue, *κ*_1_ = 0, whose associated eigenvector is the constant vector. Because network diffusion is governed by spatial gradients acting strictly on differences between connected patches, a uniform perturbation across all patches generates zero net flux. Consequently, diffusion has no effect on spatially uniform perturbations, which retain the exact reactivity profile of the isolated community—a result that is consistent with analysis of continuous-space systems [22]. Diffusion thus acts as a spatial low-pass filter on transient dynamics, suppressing fine-scale spatial perturbations more aggressively than broad-scale ones.

### Illustrative example revisited

We refer back to our introductory example (Fig. 1; see **An illustrative example**), whose behavior we can now understand in depth using its master reactivity function. We first calculate the relevant matrices for eq. 8. This system of equations has a symmetrized Jacobian

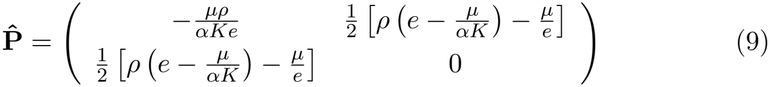

and symmetrized connectivity matrix

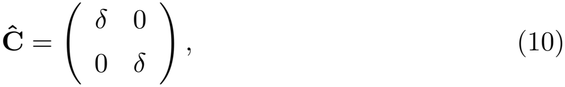

where again *δ* is a common dispersal rate for simplicity, and all other parameters are as described above. Taking the difference (eq. 8) and using the same parameter values as before gives the master reactivity function (Fig. 2)

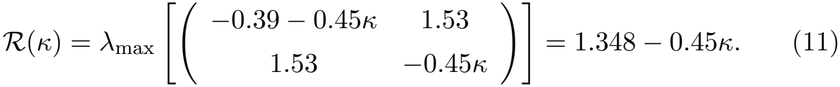

**Figure 2:**
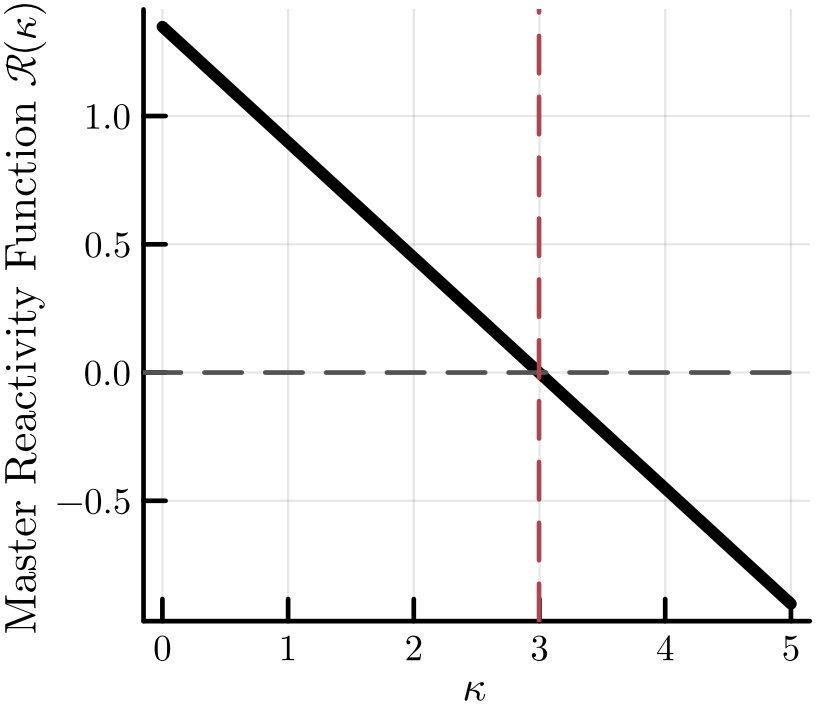
Master reactivity function. The leading Hermitian eigenvalue *ℛ*(*κ*) decreases monotonically with spatial network connectivity *κ*. The vertical dashed line marks the critical threshold *κ*_crit_ = 2.996 where the system transitions from reactive amplification to stable damping, *ℛ*(*κ*_crit_) = 0. Dynamics are given by the consumer-resource model in eq. 1. Parameters are *ρ* = 5, *K* = 8, *α* = 1, *e* = 0.8, *µ* = 0.5, and *δ* = 0.45.

Revisiting the example in Fig. 1, we can now understand why the deletion of a single link in the spatial patch network restored reactivity. As established above, reactivity is suppressed when all heterogeneous spatial modes have negative values of the master reactivity function, *ℛ*(*κ*_*m*_) *<* 0 for all *m >* 1. For the fully connected three-patch network (Fig. 1, **blue** curve), the Laplacian eigenvalues are (*κ*_1_, *κ*_2_, *κ*_3_) = (0, 3, 3). The two nonzero eigenvalues correspond to heterogeneous modes, for which *ℛ*(3) = 1.348 − 0.45 × 3 = −0.002 (Fig. 2). Thus, both heterogeneous modes are nonreactive (*i*.*e*., negative), consistent with the suppression of transient amplification observed in numerical simulations. Removing a single link shifts the Laplacian spectrum to (*κ*_1_, *κ*_2_, *κ*_3_) = (0, 1, 3). The smallest nonzero eigenvalue now yields *ℛ*(1) = 1.348 − 0.45 = 0.898 *>* 0, indicating that heterogeneous perturbations can once again undergo transient amplification (Fig. 1, **red** curve). This smallest nonzero Laplacian eigenvalue, *κ*_2_, is known as the *Fiedler value* or the *algebraic connectivity* of the network [24–26]. We can now say that reactivity is suppressed when the Fiedler value exceeds a sharp threshold, *κ*_c*rit*_ (Fig. 2, vertical line), which will be unique for different combinations of local dynamics, **P**, and emigration rules, **C**.

### Spatial topological drivers of reactive damping

We have seen that the effects of spatial network structure on transient dynamics enter only through the eigenvalues of the graph Laplacian, and that reactive damping occurs when *ℛ* (*κ*_*m*_) *<* 0 for every heterogeneous spatial mode *m >* 1. Because *ℛ* is strictly decreasing, this is equivalent to *κ*_2_ *> κ*_crit_, such that the Fiedler value alone decides whether local reactivity is expressed at the metacommunity scale following spatially heterogeneous perturbations.

It is therefore reasonable to ask what features of a landscape make the Fiedler value large or small. Two topological properties of the dispersal network in particular bound it through Cheeger’s inequality [26, 27],

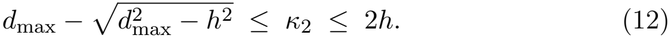

The first property is the maximum degree, *d*_max_, the largest number of dispersal links at any single patch. The second is the *Cheeger constant, h* (also called the isoperimetric number [27]), which measures the severity of the network’s worst bottleneck. To compute it, imagine splitting the patches into two groups and counting the links that cross the split. The Cheeger constant is the smallest such count per patch in the smaller group, *h* = min 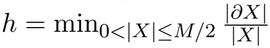, where |*∂X*| is the number of links between a patch subset *X* and the rest of the network. A small *h* means that some sizeable part of the landscape is joined to the remainder through only a few dispersal pathways.

Because *ℛ* decreases with *κ*, eq. 12 translates into bounds on reactivity,

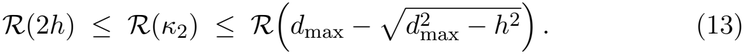

The left inequality gives the more broadly useful result. If *h < κ*_crit_*/*2, then *ℛ* (2*h*) *>* 0, and heterogeneous reactivity persists in every network with that Cheeger constant, regardless of its maximum degree or any other structural detail. What this means is that a single weak cut in space is enough to undo reactive damping, and no amount of connectivity elsewhere in the landscape can compensate. This is exactly what happens in our example (Fig. 1). Removing link (1, 3) leaves a path with *h* = 1 *< κ*_crit_*/*2 ≈ 1.50, so the return of reactivity is guaranteed without any additional information.

The right inequality gives the converse, a sufficient condition for damping. Damping is guaranteed if the lower bound in eq. 12 exceeds *κ*_crit_, 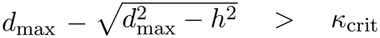. The left side never exceeds *d*_max_, so this requires *d*_max_ *> κ*_crit_. In that case we can isolate the root and square both sides leaving

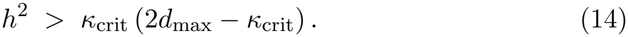

This criterion depends only on *h* and *d*_max_, and so applies to a whole class of networks without requiring their spectra. It is also hard to satisfy, because *h* and *d*_max_ cannot vary independently. The Cheeger constant cannot exceed roughly half the mean degree, *h* ≲ *d*_mean_*/*2 [27], and the mean degree cannot exceed the maximum, *d*_mean_ ≤ *d*_max_. The right side of eq. 14 increases with *d*_max_, so replacing *d*_max_ by the smaller *d*_mean_ weakens the condition. Chaining these inequalities, any network that satisfies eq. 14 must also satisfy

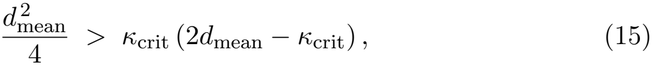

a quadratic in *d*_mean_ with roots 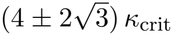. The smaller root is ruled out, because *d*_max_ *> κ*_crit_, and so we have the condition *d*_mean_ ≳ (4 + 2√3) *κ*_crit_ ≈ 7.5 *κ*_crit_. In our example (Fig. 1), *κ*_crit_ ≈ 3 (Fig. 2), so damping can be guaranteed from *h* and *d*_max_ alone only if the average patch has roughly 22 or more dispersal links and every cut through the landscape leaves roughly 11 or more links per patch on its smaller side. Fig. 3 shows the consequence. The upper bound crosses zero partly in a region that no network can occupy (over the parameter range shown).

**Figure 3:**
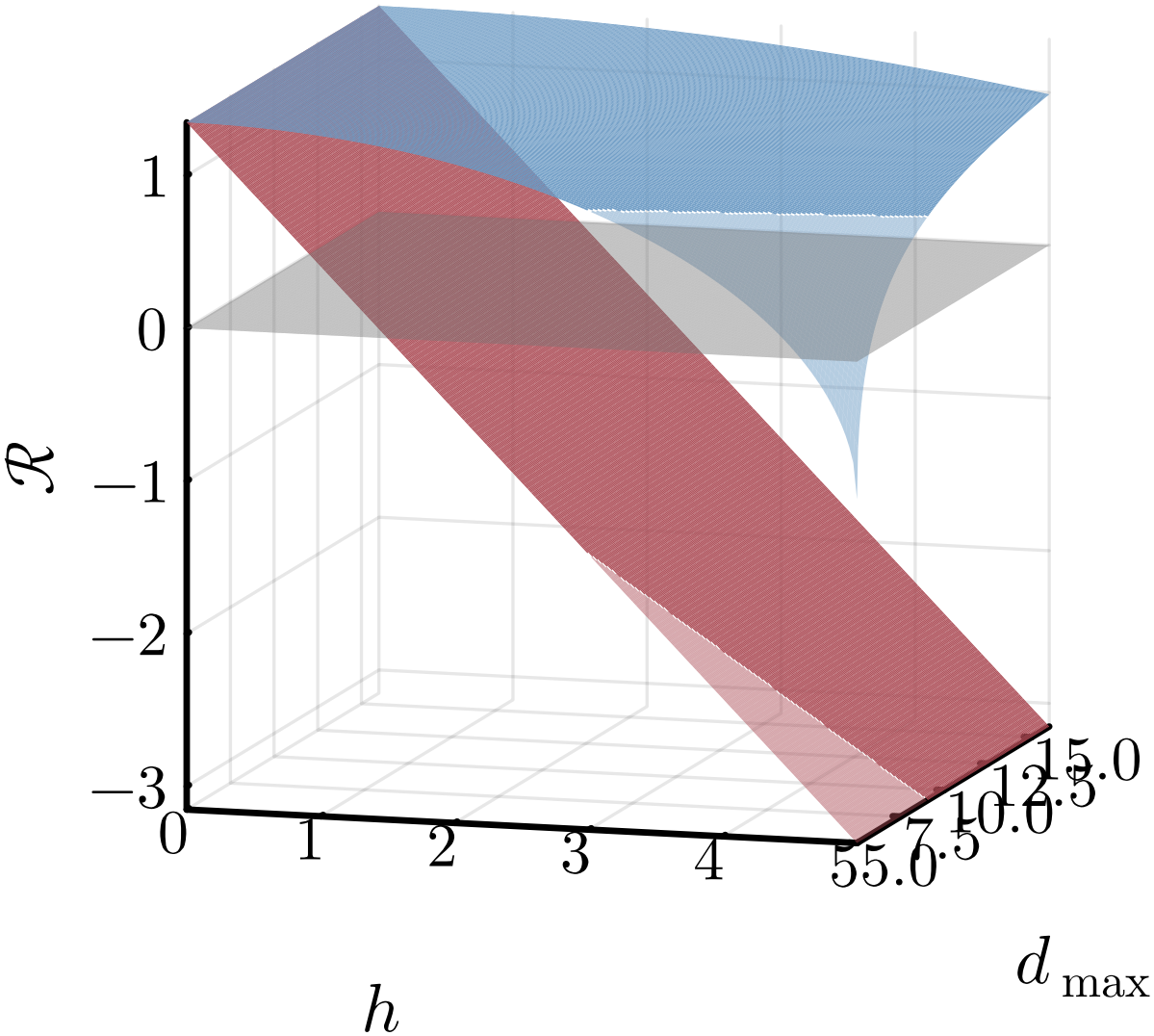
Cheeger bounds on reactivity. Upper and lower bounds on the maximum reactivity of heterogeneous spatial modes, *ℛ*(*κ*_2_), as functions of the Cheeger constant, *h*, and maximum degree, *d*_max_. The upper bound in **blue**, 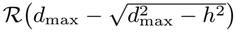, defines a sufficient condition for reactive damping: where this surface falls below zero, all heterogeneous modes are guaranteed to be nonreactive. The lower bound in **red**, *ℛ*(2*h*), does not depend on *d*_max_. Where it remains above zero, heterogeneous reactivity is guaranteed to persist on all networks. The gray plane indicates zero reactivity. Lighter, semi-transparent regions of each surface mark combinations of *h* and *d*_max_ that no network can attain [27]. Where the two bounds lie on opposite sides of the plane, the outcome is inconclusive and requires direct calculation of *κ*_2_. The lower bound is valid for all connected networks other than *K*_1_, *K*_2_, and *K*_3_. Model and parameters same as in Figs. 1–2.

The two bounds are therefore asymmetric. A single severe dispersal bottleneck somewhere in the landscape is enough to guarantee reactivity regardless of connectivity elsewhere, but guaranteeing damping from topology alone requires dense connectivity everywhere. Because the latter condition is only sufficient, networks that fail it can still exhibit damping, which can be confirmed by direct calculation of the spatial network’s Fiedler value (*e*.*g*., Figs. 1-2). As we’ve shown (eq. 8), this requires only an *S* × *S* eigenvalue calculation rather than analysis of the full *SM* × *SM* meta-Jacobian (eq. 4).

## Discussion

Dispersal is critical for the long term dynamics of spatially structured communities [11, 12, 14, 34, 35]. We find that it also shapes their transient dynamics, and that this depends on the spatial arrangement of dispersal corridors in a landscape. Namely, we show that the capacity for a metacommunity to amplify or damp disturbances on short time scales depends on whether a key spectral property of the spatial network—its Fiedler value [24]—exceeds a critical value. The Fiedler value is low when a network has severe bottlenecks [25, 27, 28], and removing links can never raise it [24]. A landscape can thus begin responding violently to perturbations through the loss of dispersal corridors alone, even when every habitat patch remains intact. A sufficiently severe spatial bottleneck guarantees these dynamics no matter how well-connected the network is elsewhere (Fig. 3; eq. 12).

Spatial corridors in real metacommunities are lost through natural and human-driven environmental changes processes [36]. These range from climatic events that lead to the loss of physical corridors, like ice bridges among islands [37–39], to anthropogenic changes in land use or hydrology [40–42], and even changes in effective coupling by human-mediated dispersal [43]. Our results suggest that these changes can undermine the capacity of the system to damp transient amplification of disturbances at large scales, especially where a few corridors are all that join otherwise densely connected regions.

Our example is deliberately minimal, considering a consumer-resource pair whose species disperse randomly (*i*.*e*., diffusion) and independently of one another. A natural next step is to use the theory to study larger foodwebs with density-dependent and adaptive movement rules [44, 45]. Extending the theory in these ways means specifying the dispersal coupling matrix **C** (eq. 8) for richer systems, but this is where the difficulty lies. Emigration rules are completely unknown for most species [34], partly because they represent nonlinear combinations of locomotor capabilities, population-scale effects, and behavioral decision-making. Specifying **C** therefore introduces many assumptions and free parameters. We propose that eigenvalue interlacing could offer a way forward. It allows properties of larger foodwebs that stem from symmetric matrices (*e*.*g*., eq. 8) to be inferred from their constituent motifs [6], which can include both interaction and spatial motifs. For example, if the consumer–resource metacommunity studied in Fig. 1 is embedded in a larger foodweb, its reactivity bounds that of the larger system from below [6]. This could eventually lead to a tractable atlas of the spatial conditions under which reactivity persists in complex foodwebs, without a separate analysis for each unique metacommunity.

These results may also provide insights into reserve design and conservation, where the configuration of dispersal corridors can be potentially manipulated (*e*.*g*., [46]). Our results predict that metacommunities organized into densely connected clusters, with relatively few connections between them, will require greater dispersal to suppress transient reactivity than networks in which connections are distributed more evenly across the landscape. In this context, adding redundant dispersal routes that bridge otherwise weakly connected regions could increase network connectivity in ways that promote reactive damping. This perspective could help identify not only which connections are most important to maintain, but also existing metacommunity structures that may be more likely to respond violently to perturbations. It also highlights a potential limitation of strategies focused on establishing highly connected hub patches, since increasing maximum degree alone does not necessarily improve the system’s capacity to absorb disturbances. Instead, conservation strategies may benefit from prioritizing strategically-located corridors that mitigate large-scale spatial “pinch points” [47] in animal movement.

Despite this, it is not clear that reducing reactivity should necessarily be a conservation goal. When reactivity promotes the formation of spatial patterns [17], for example, it may generate self-organized spatial heterogeneity across landscapes with potential benefits for biodiversity. From a fundamental perspective, our results provide a framework for predicting how changes in landscape connectivity, such as the addition or removal of dispersal corridors, alter ecosystem reactivity at large spatial scales. From an applied perspective, the challenge is to understand when enhancing or suppressing reactivity is more likely to benefit ecosystems and biodiversity.

## Acknowledgments

We thank T. Gross for helpful discussions. A.A.C. was supported by a Presidential Fellowship Award from Florida Atlantic University. A.A.C., E.F., and A.K.F. were supported by National Science Foundation grant no. EF-2222478.

